# Systemic transcriptomic and salivary proteomic profiling of Periodic Fever, Aphthous Stomatitis, Pharyngitis, and Adenitis

**DOI:** 10.64898/2026.12.11.770560

**Authors:** Sivia K. Lapidus, Tara Lozy, Ellen Hakim, Tresa Ambooken, Elahe Golalipour, Sohail Adonimohammed, Jennifer E. Weiss, Suzanne C. Li, Hannah Aalemansour, Elizabeth Titova, Amanda Nowakowski, Aryeh Lejtman, Jeanette Haugh, Aaron Sebbag, Junfeng Ma, Raju Shivarathri, Ariel A. Aptekmann, Jigar V. Desai

## Abstract

**Background:** PFAPA (Periodic Fever, Aphthous Stomatitis, Pharyngitis, and Adenitis) is the most common pediatric autoinflammatory periodic fever syndrome^1^, yet despite unique inflammatory signatures identified in studies, PFAPA lacks validated disease-specific biomarkers to predict flares or guide therapy^2–7^. We hypothesized that systemic transcriptomic and salivary proteomic profiling could define flare-associated innate immune programs and reveal candidate signatures.

**Methods:** 10 PFAPA patients were evaluated during febrile flares and asymptomatic intervals. Clinical and laboratory parameters were compared across disease states. Blood RNA-sequencing with differential expression and enrichment analyses was integrated with untargeted mass spectrometry-based salivary proteomics. Pathway concordance and semantic similarity analyses were used to compare systemic and salivary molecular signatures.

**Results:** Symptomatic PFAPA flares were associated with neutrophilia, elevated C-reactive protein, and a systemic transcriptional program marked by induced IL-1, interferon, complement, and neutrophil activation pathways. A 20-gene classifier derived from the transcriptome data was able to distinguish between flare and non-flare transcriptional states. Salivary proteomics revealed concordant enrichment of complement, acute phase, neutrophil, and microbial response pathways, with similarity between systemic and mucosal signatures.

**Conclusions:** PFAPA flares reflect coordinated systemic and oral mucosal innate immune activation. Integrated blood transcriptomic and salivary proteomic profiling yields a flare-associated gene signature and highlights saliva as a minimally invasive compartment for biomarker discovery and individualized care.

## Introduction

PFAPA (Periodic Fever, Aphthous Stomatitis, Pharyngitis, and Adenitis) syndrome is the most common autoinflammatory periodic fever syndrome of childhood^1^. PFAPA is characterized by regularly recurring episodes of high fever, typically lasting 3-7 days and recurring every 2-8 weeks with associated oropharyngeal features, such as minor aphthae, pharyngitis, and cervical lymphadenopathy ^2–11^. Laboratory parameters in prior cohorts show relative leukocytosis, neutrophilia, relative lymphopenia, and elevated inflammatory markers (C-reactive protein – CRP, erythrocyte sedimentation rate – ESR) during PFAPA flares relative to non-flare intervals^12^. PFAPA also causes impairment in quality of life with poor well-being and the increased fatigue influences psychosocial functioning^3,13^. PFAPA families experience missed work-days and disrupted life events^14^. Furthermore, diagnostic delays in PFAPA may lead to invasive testing frequently in young children and unnecessary antibiotic use^3,9,15^. Multiple therapeutic approaches have been proposed in PFAPA with a limited understanding of predictors of response^16–18^. Additionally, given the unpredictability of when PFAPA is outgrown, it is challenging to direct therapy^19,20^.

The investigation of biomarkers is paramount in developing the basis for testing to minimize diagnostic delay, minimize unnecessary invasive testing in young children, and personalize therapeutic approaches.

Previous studies have identified a distinct systemic inflammatory transcriptional signature during PFAPA flares, marked by elevated expression of interleukin-1 (IL-1), complement, and interferon (IFN) signaling pathways^6,21^. Given the predominance of oropharyngeal symptoms, we hypothesized that saliva collected during symptomatic flares would reveal a distinct molecular profile compared to asymptomatic periods. Our objective is to evaluate whether saliva is a matrix for predicting PFAPA flare.

## Materials and Methods

### Patient Cohort

PFAPA patients were recruited under a study protocol after obtaining informed parental consent and assent if the patients were 7 years old or above, as approved by the Hackensack Meridian Institutional Review Board (IRB) (Protocol, Pro2022-0831 Salivary Biomarker Predictors of PFAPA (Periodic Fever, Aphthous Stomatitis, Pharyngitis and Cervical Adenitis) Flares) between April 2023-April 2024. Ten PFAPA patients (age 8 (IQR: 6 - 11) years ) were recruited if they fulfilled the inclusion/exclusion criteria specified in the Childhood Arthritis Rheumatology and Research Alliance (CARRA) PFAPA CTP^16^. Flare was defined as a typical febrile attack, ideally evaluated with samples collected within 48 hours of onset of fever. Non-flare was defined as at least 7 days after the completion of the prior febrile attack/recent infection. The following medications were avoided before sample collection to minimize confounders: 1) Montelukast (for asthma patients with physician approval) within 36 hours, 2) Cimetidine (Tagamet), Ranitidine (Zantac), Famotidine (Pepcid) within 14 days, 3) corticosteroids within 7 days, and 4) non-steroidal anti-inflammatory drugs (e.g., ibuprofen, naproxen) within 12 hours (if febrile). After sample collection, these medications can be resumed as needed. Any deviations from these criteria were documented at the time of sample collection.

Patients were evaluated during febrile attacks and asymptomatic periods. Patient, parent and physician questionnaires were collected with self-reported ancestry to an open-ended question. Blood was collected for clinical and research purposes, while saliva was collected for research purposes. Salivary samples were collected via passive drooling, as detailed under the section "Saliva Collection" below. Detailed demographic information, disease history, symptom duration, and frequency of flares are elucidated in **Table 1**. Clinical laboratory parameters (blood immunophenotyping, CRP, and ESR) were determined at the Hackensack University Medical Center medical laboratory and are depicted in **Figure 1**.

**Figure 1.**
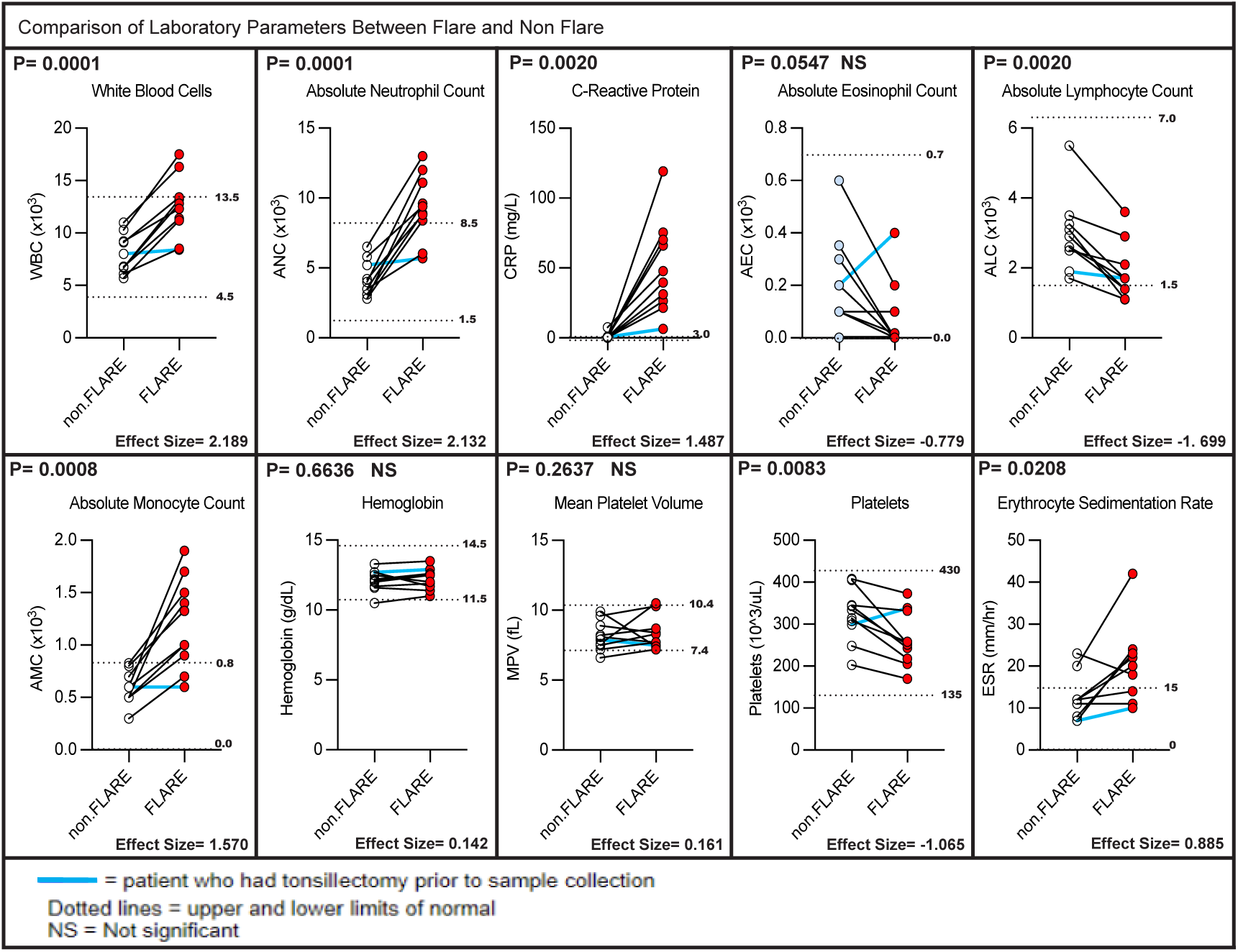
Laboratory parameters during PFAPA flares versus non-flare visits. Paired measurements of routine clinical laboratory values obtained from the patients during asymptomatic (non-flare) and symptomatic flare visits are shown for white blood cell count (WBC), absolute neutrophil count (ANC), C-reactive protein (CRP), absolute eosinophil count (AEC), absolute lymphocyte count (ALC), absolute monocyte count (AMC), hemoglobin, mean platelet volume (MPV), platelet count, and erythrocyte sedimentation rate (ESR). Each line connects non-FLARE (open circles) and FLARE (red-filled circles) values from an individual patient (N = 10); symbols with a distinct outline (in blue) indicate patients who had undergone tonsillectomy prior to sample collection. Dotted horizontal lines mark the upper and lower limits of the reference range for each parameter. P values were computed using paired t test and are shown above each panel together with the effect size; “NS” indicates statistically non-significant differences. Abbreviations: PFAPA - periodic fever, aphthous stomatitis, pharyngitis, adenitis.

**Table 1.** Clinical characteristics of PFAPA Cohort. Descriptive statistics are presented for the clinical characteristics of the PFAPA cohort. Data were not collected for “How patient feels with episode” or “How episode affects function” during non-flare visits. Abbreviations: Interquartile Range (IQR).

|  | **Patients** (n = 10) |  |
|---|---|---|
| **Age of Disease Onset,** (Months) - Median (IQR) | 32 (12 - 78) |  |
| **Sex – Male,** n (%) | 7 (70) |  |
| **Duration of Episode,** (d) - Median (IQR) | 3.75 (3.00 - 4.25) |  |
| **Interval Between Episodes,** (d) - Median (IQR) | 36 (24 - 46) |  |
| **TMax,** (°F) - Median (IQR) | 104.9 (103.4 - 105.2) |  |
|  | **Flare** (n = 10) | **Non-Flare** (n = 10) |
| **Aphthous Ulcers,** n (%) | 5 (50) | 1 (10) |
| **Pharyngitis,** n (%) | 10 (100) | 0 (0) |
| **Cervical Lymphadenopathy,** n (%) | 8 (80) | 1 (10) |
| **Tonsillar Grading,** Median (IQR) | 3 (3-4) | 1 (0-2) |
| **How patient feels with episode,** (0=best, 10=worst) - Median (IQR) | 8 (6-8) |  |
| **How episode affects function,** (0=best, 10=worst) - Median (IQR) | 8 (6-9) |  |
| **How patient has felt in the last 7 days,** (0=best, 10=worst) - Median (IQR) | 3 (1-8) | 0 (0-0) |

### Saliva collection

Saliva was collected *via* passive drool collection method for 60-120 minutes using the SalivaBio children’s swabs (Salimetrics) that were subsequently squeezed into a swab storage tube. Immediately after the collection, the saliva was flash-frozen by placing it on dry ice and transported to a -80°C freezer for long-term storage.

### RNA isolation from blood

For RNA isolation, 2 mL blood was collected in Tempus^TM^ Blood RNA tube (Thermo Fisher Scientific), mixed by vigorous shaking for 10 seconds, and stored at -80°C until ready for RNA isolation. The RNA isolation was performed as per the manufacturer’s instructions.

### RNA sequencing

Bulk RNA sequencing was performed by Novogene. Messenger RNA was enriched from total RNA using poly-T oligo-attached magnetic beads, fragmented, and reverse-transcribed using random hexamer primers. Following second-strand synthesis, sequencing libraries were generated by end repair, A-tailing, adapter ligation, size selection, PCR amplification, and purification. Libraries were quantified by Qubit and real-time PCR, assessed for fragment-size distribution by Bioanalyzer, pooled, and sequenced on an Illumina NovaSeq X Plus platform. Raw sequencing reads were quality-filtered to remove adapter contamination, reads containing >10% undetermined bases, and reads with >50% low-quality bases (Phred score ≤5).

### RNA-seq data processing and analysis

Quality-filtered reads were assessed using FastQC and aligned to the human reference genome using STAR^22^. Gene-level counts were analyzed with DESeq2^23^, modeling patient identity to account for the paired flare and non-flare samples. Normalized expression values were used for principal component analysis. Differentially expressed genes were defined by a Benjamini–Hochberg-adjusted P value^24^ <0.05 and an absolute log2 fold change >1. For pathway analysis, genes were ranked using the DESeq2 test statistic and analyzed by preranked gene set enrichment analysis implemented in GSEApy^25^ against the MSigDB^26^ Hallmark and Gene Ontology Biological Process collections^27^; pathways with an FDR q-value <0.05 were considered significant <u>Random Forest Model.</u> RNA-seq data were fed into a random forest model^28^ as an exploratory tool to identify which differentially expressed genes were predictive of PFAPA flares. Within-sample normalization was performed prior to splitting the data into training (80%) and testing (20%) sets. Hyperparameter tuning was performed using the *RandomizedSearchCV* from scikit-learn (version 1.7.1)^29^ to determine the number and maximum depth of the decision trees for the model. Model evaluation metrics such as accuracy, recall, precision and area under the curve (AUC) were calculated to determine model fit with training and testing data. All samples were run on the final model and the top 20 most important predictors of a PFAPA flare were subsetted and visualized using the *TreeExplainer* (version 0.48.0) Shapley Additive exPlanations (SHAP) plot^30^.

### Salivary proteomics

Proteins were extracted from the saliva samples via trichloro acetic acid (TCA) and acetone-mediated precipitation. Briefly, TCA was added to saliva at a final concentration of 20% v/v, mixed thoroughly and incubated overnight at 4°C. The precipitated proteins were centrifuged at 13000 rpm for 30 minutes, washed twice with acetone, and allowed to dry. From the protein pellet, 50 μg of dissolved protein was loaded onto an S-Trap^31^ column for on-column digestion with trypsin/Lys-C. The protein digests were then extracted, cleaned up, and analyzed by nanoUPLC-MS/MS (i.e., nanoAcquity UPLC coupled with an Orbitrap Lumos mass spectrometer) in data-independent acquisition (DIA) mode, with settings similar as described previously (PMID: 35181835).

### Proteomic data analysis

Analysis of DIA raw files was done by using Spectronaut (Biognosys, v17) in DirectDIA. All settings are default. In brief, dynamic retention time prediction with local regression calibration was selected. Interference correction on MS and MS2 level was enabled. The Qvalue Cutoff was set to 1% at peptide precursor and protein level using scrambled decoy generation and dynamic size at 0.1 fraction of library size. MS2-based quantification by area was used, enabling local cross-run normalization. Differentially expressed proteins were compared between flare and non-flare states using the Wilcoxon Signed-Rank Test. Adjustments to *p*-values were made using the False Discovery Rate (FDR) and a *q*-value = 0.05.

### Statistical analyses

Descriptive analyses are presented using median, interquartile range, absolute and relative proportions, as appropriate. To determine statistical significance, 2-sided paired *t* test or 2-sided Wilcoxon test were used, based on the data distribution. A *P-*value of less than 0.05 was considered statistically significant.

## Results

### Symptomatic flares in PFAPA are associated with a distinct systemic inflammatory transcriptome

To characterize the molecular perturbations associated with PFAPA flares, we prospectively enrolled 10 patients (see **Table 1** for detailed patient characteristics including data from patient, parent and physician questionnaires) for paired collections of whole blood during both symptomatic (flare) and asymptomatic (non-flare) stages for RNA-seq-based transcriptome profiling. The PFAPA cohort was of mixed ancestry, had flare visits before non-flare visits (interval between visits was a median of 20 days with an Interquartile Range (IQR): 15-21 days), and had a disease duration before flare visits of a median of 1.5 years (IQR: 0-4 years). Principal component analysis (PCA) of the RNA-seq data revealed a clear separation of samples based on their flare status along the first principal component, highlighting a predominant impact of the disease activity on the transcriptome (**Figure 2A**). Next, we performed differential gene expression analysis and identified 2,623 significantly altered genes (false discovery rate FDR < 0.05, fold change > 2), with 1,701 genes upregulated and 922 downregulated during flare (**Figure 2B**). Consistent with previous microarray-based studies, we observed robust induction of genes associated with IL-1 /inflammasome activation (e.g., *IL1B*, *CASP1*), interferon response (e.g., *ISG15, IFIT1/2/3*), and the complement cascade (e.g., *C1QA/B, C2, CFB*; Figure 2C) during flare. Additionally, we noted increased expression of genes encoding chemokine receptors involved in monocyte and neutrophil trafficking, while decreased expression of T cell-associated transcripts (e.g., *CD3D*, *CD3G*, *ITK*; **Figure 2C**) was noted, highlighting an activation of the innate immune axis.

**Figure 2.**
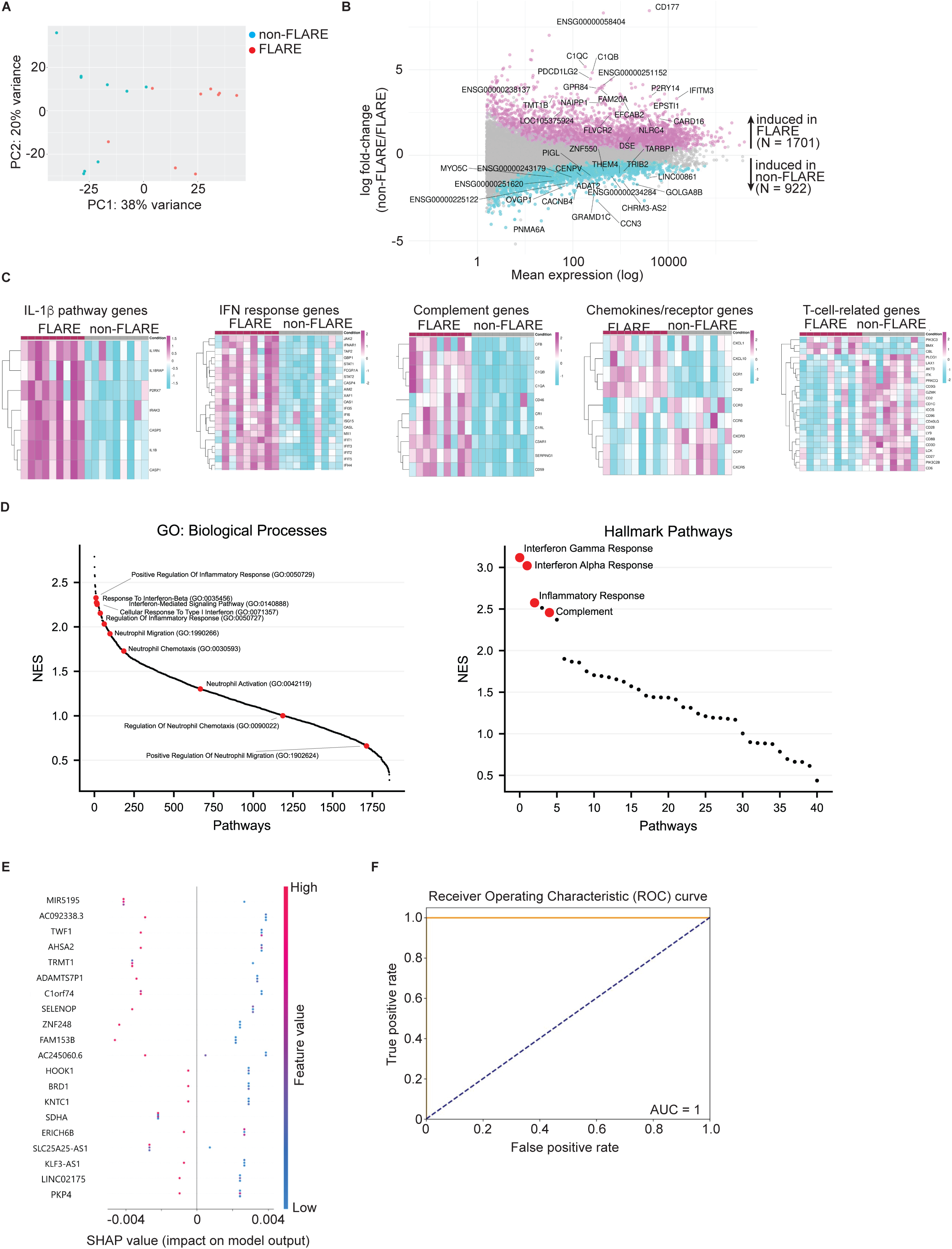
Whole-blood transcriptomic signatures distinguishing PFAPA flares from non-flare visits. **A.** Principal component analysis (PCA) of whole-blood transcriptome data separates the symptomatic FLARE (red) from asymptomatic non-FLARE (teal) samples along the two principal components PC1 (38% of variance explained) and PC2 (20% of variance explained). **B.** Mean gene expression (x-axis, log scale) versus log fold-change (y-axis, non-FLARE/FLARE) MA plot highlighting genes induced during FLARE (negative log fold-change; cyan) versus genes induced during non-FLARE (positive log fold-change; purple); numbers indicate the total number of genes significantly induced in each state (FLARE, N = 1701; non-FLARE, N = 922). **C.** Heatmaps of selected gene sets showing coordinated regulation between FLARE and non-FLARE states for IL-1 pathway genes, type I/II interferon (IFN) response genes, complement genes, chemokines and chemokine receptor genes, and T-cell–related genes. Rows represent individual genes and columns represent samples; expression values are scaled per gene to emphasize relative up- or down-regulation. **D.** Gene set enrichment analysis (GSEA) of blood transcriptomes, showing normalized enrichment scores (NES) for Gene Ontology (GO) Biological Process pathways (left) and Hallmark pathways (right). Pathways related to inflammatory responses, interferon signaling, neutrophil activation/migration, and complement are highlighted, indicating robust enrichment during PFAPA flares. **E.** Random forest classifier feature-importance summary plot displaying SHAP values for the top 20 features (transcripts) contributing to discrimination between FLARE and non-FLARE samples; point color denotes the relative importance of each feature. **F.** Receiver operating characteristic (ROC) curve for the random forest classifier showing performance in distinguishing FLARE from non-FLARE samples in this cohort (area under the curve [AUC] = 1.0).

Gene Set Enrichment Analysis (GSEA)^33^ using the Molecular Signatures Database (MSigDB) pathways^26^ supported these findings, with significant enrichment of IL-1 signaling, interferon responses, complement and coagulation cascades, Toll-like receptor signaling, and neutrophil degranulation pathways in flare samples (**Figure 2D; Supplemental Table 1**). These results point to a prominent activation of inflammatory pathways during symptomatic episodes and a distinct flare-associated systemic transcriptome; such a distinct flare-associated transcriptome can aid in identifying predictive features associated with the PFAPA flare. Indeed, random forest-based analysis of the DEGs revealed a signature of 20 transcripts that was highly predictive of distinguishing PFAPA flare from non-flare. The relative contribution and directionality of these 20 transcripts to the model are summarized in the SHAP feature-importance plot (**Figure 2E**), and the receiver operating characteristic (ROC) curve demonstrates its ability to reliably discriminate between flare and non-flare states in this cohort (area under the curve [AUC] = 1.0; **Figure 2F**).

In line with this transcriptional inflammatory profile, clinical laboratory data from the same patients demonstrated significant elevations in serum C-reactive protein (CRP) levels and marked leukocytosis during flare episodes. This included increased circulating neutrophils and monocytes, along with relative lymphopenia (**Figure 1**), further supporting a systemic inflammatory shift during flare.

### Symptomatic flares in PFAPA are characterized by an inflammatory salivary proteome

Given the oropharyngeal presentation of PFAPA symptoms, we hypothesized that the oral mucosa would exhibit flare-associated molecular perturbations that mirror the systemic state. To this end, we collected saliva as a non-invasive matrix to perform proteomic analyses in paired flare and non-flare specimens. From 50 µg of total protein, we were able to detect 1140 distinct proteins, irrespective of the flare status. We then sought to determine whether we could distinguish distinct biological processes that are differentially enriched during symptomatic PFAPA flares based on the salivary proteomics data. GSEA of Gene Ontology Biological Processes (GO:BP) revealed significant enrichment during flare for “Complement activation,” “Neutrophil degranulation,” and “Inflammatory response,” among other innate-immune pathways (**Figure 3A, B; Supplemental Table 2**). These results demonstrate that similar to the systemic transcriptome, a similarly enhanced inflammatory molecular signature is also present at the oral cavity during symptomatic PFAPA flares.

**Figure 3.**
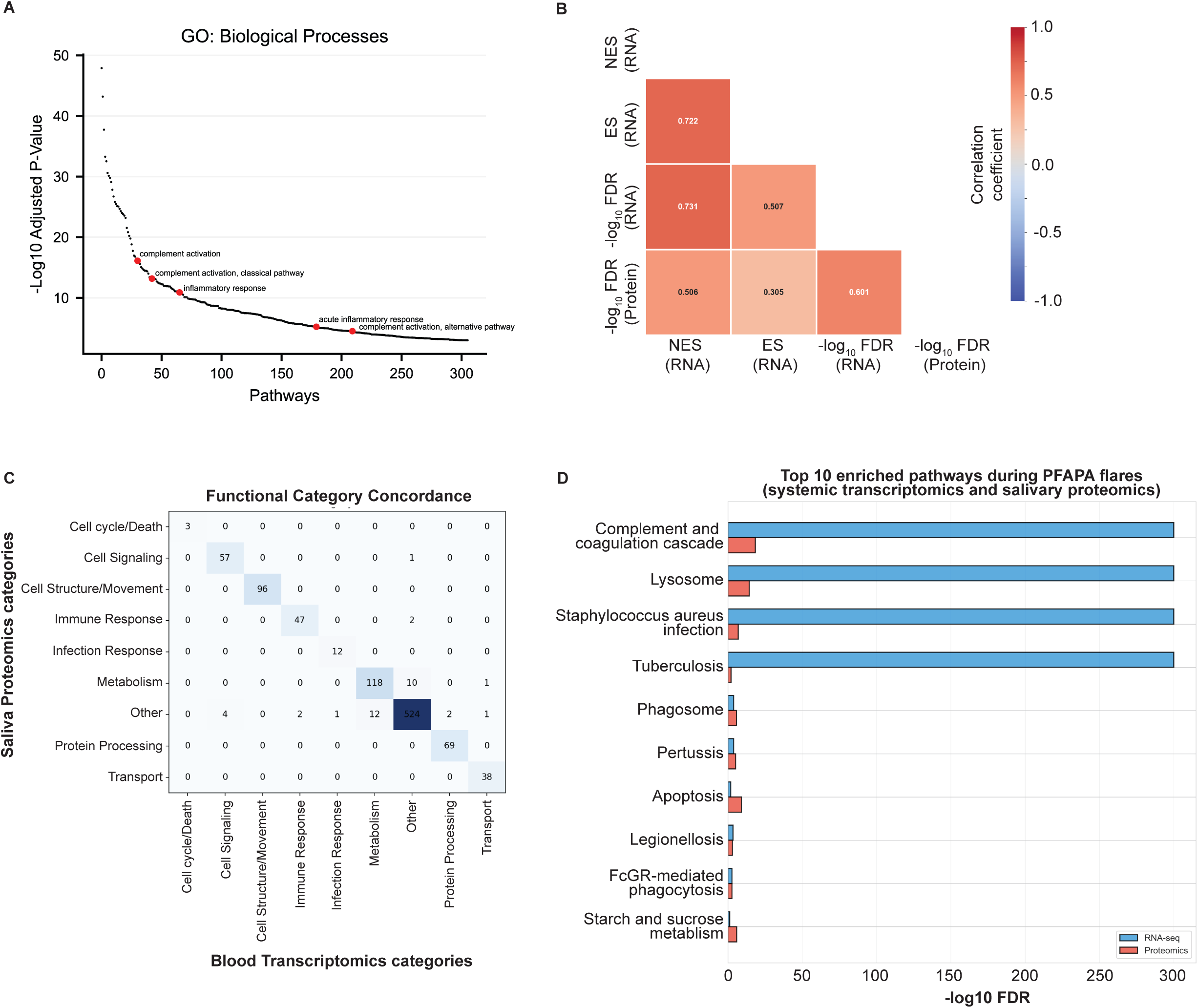
Concordant systemic and salivary pathway activation during PFAPA flares. **A.** GO Biological Process enrichment of salivary proteomics data during FLARE, plotted as -log10 adjusted P-value for each pathway. Pathways related to complement activation (classical and alternative pathways) and acute inflammatory responses are highlighted. **B.** Correlation matrix summarizing the concordance between transcriptomic and salivary proteomic enrichment metrics across shared pathways. Tiles display Pearson correlation coefficients between normalized enrichment scores (NES), enrichment scores (ES), and -log10 FDR values derived from RNA-seq versus proteomics. **C.** Functional category concordance heatmap comparing pathway-level categories represented in salivary proteomics (rows) and blood transcriptomics (columns). Numbers within tiles indicate the count of pathways shared between categories. **D.** Top 10 enriched KEGG pathways^42^ during PFAPA flares, showing -log10 FDR for RNA-seq (systemic transcriptomics) and salivary proteomics for each pathway.

To compare the observed molecular programs across compartments and modalities (i.e., whole blood transcriptome and salivary proteome), we performed semantic-similarity analysis of enriched Gene Ontology categories between flare vs. non-flare states in saliva (proteome) and blood (transcriptome). We identified 964 categories, which were highly concordant between the systemic transcriptomics and salivary proteomics analyses, and included high-level themes such as “Infection response” and “Immune response” (**Figure 3C**); these demonstrated strong cross-modal agreement between systemic and mucosal inflammatory signatures.

## Discussion

In the current study, we performed systemic transcriptomics and salivary proteomics profiling of a well-characterized PFAPA cohort to provide a high-resolution molecular signature of the symptomatic flare, reinforcing and extending previous findings and suggesting new avenues for biomarker discovery and understanding pathogenesis.

Whole-blood RNA-seq revealed a robust flare-associated inflammatory transcriptional program that is consistent with a prior microarray-based profiling of an independent cohort^6^. In agreement with the prior studies using whole blood and tonsillar tissues, symptomatic episodes were characterized by induction of IL-1-linked inflammatory pathways, activation of the complement cascade, and interferon signaling^6,7,34^. Notably, while IFNγ-associated chemokine induction has been reported previously in peripheral blood during PFAPA flares, our cohort demonstrated a strong type I interferon transcriptional signature during flare; this pattern resembles interferon-driven programs observed in systemic autoimmune diseases such as systemic lupus erythematosus, dermatomyositis, and Sjögren’s syndrome, and may suggest broader immune dysregulation during PFAPA flares^35–38^. Functionally, the transcriptomic enrichment of neutrophil degranulation and chemotactic programs, together with clinical leukocytosis, neutrophilia, and monocytosis, supports an acute, predominantly innate immune inflammatory burst during symptomatic periods. Conversely, the observed relative lymphopenia is consistent with a transient shift in circulating immune composition toward innate effector populations during flare.

Given the hallmark oropharyngeal manifestations of PFAPA, particularly aphthous stomatitis and pharyngitis, we next interrogated the salivary proteome across flare and non-flare states. To our knowledge, this is the first study to profile the salivary proteome comprehensively in PFAPA. Strikingly, salivary proteomics revealed a flare-associated program that mirrored the systemic transcriptome, including enrichment of complement activation and neutrophil degranulation pathways. Moreover, cross-compartment semantic similarity analyses demonstrated strong concordance between enriched immune processes observed in the blood transcriptome and saliva proteome. These findings suggest that the oropharyngeal features of PFAPA are not simply localized sequelae of fever but rather reflect mucosal participation in the broader inflammatory flare biology. From a translational standpoint, this concordance supports saliva as an accessible, repeatable, non-invasive, and child-friendly biospecimen that could facilitate longitudinal sampling and accelerate discovery of diagnostic and predictive biomarkers. Collectively, these findings further expand our understanding through a deeper molecular characterization of PFAPA-associated pathology.

We acknowledge several limitations. First, our cohort size was modest, which constrains power for identifying and generalizing PFAPA-specific salivary signatures. While the systemic flare-associated program reproduced established findings, the salivary proteomic profile requires validation in larger, independent cohorts. Second, to establish specificity of the molecular signature unique to PFAPA, future studies are warranted aimed at comparing PFAPA to other pediatric inflammatory and infectious syndromes that share overlapping clinical phenotypes. Third, although our multi-omic approach defines flare-associated biology, the central clinical challenge, i.e., predicting the cyclical onset of future episodes, remains unresolved. One plausible framework, supported by prior work and consistent with our findings, is that PFAPA may involve an altered threshold for innate immune activation at mucosal surfaces, potentially reflecting immature or dysregulated host-microbiota tolerance and/or aberrant innate “training.”^21,39–41^. In this model, flares represent exaggerated yet self-limited inflammatory responses that are readily aborted by corticosteroids, consistent with their dramatic clinical efficacy^16,20^; however, the persistence of recurrence indicates that upstream drivers of periodicity and reset mechanisms remain to be defined.

In conclusion, our study confirms a systemic, innate immune-driven inflammatory signature in PFAPA flares and, importantly, reveals a highly concordant inflammatory profile in the saliva. These data advance our molecular understanding of PFAPA and strongly support the development of non-invasive, molecular-based tools to improve diagnosis and personalize treatment for this common autoinflammatory condition.

## Abbreviations

AUC (area under the curve), CARRA (Childhood Arthritis Rheumatology and Research Alliance), DEGs(Differentially Expressed Genes), False Discovery Rate (FDR), IRB (Institutional Review Board), PFAPA (Periodic Fever, Aphthous Stomatitis Pharyngitis and Cervical Adenitis), SHAP (Shapley Additive exPlanations)

## Acknowledgements

We would like to acknowledge Kalpana Manthiram MD MS, Daniel Kastner MD Ph.D, Yukiko Kimura MD, Anna Broder MD, Adela Karuli MS, Seoyeon Kim, Justine Griswold, Mary Ellen Riordan, and David Perlin PhD for their input in the project. The Mass Spectrometry and Analytical Pharmacology Shared Resource is partially supported by NIH/NCI grant P30 CA051008. The instrument Orbitrap Lumos Tribrid mass spectrometer was partially supported by Dekelbaum Foundation. Jigar V Desai is supported by a grant from the National Cancer Institute (R21CA293616) and startup funds from the Center for Discovery and Innovation at Hackensack Meridian Health. Sivia Lapidus is supported by grants from the Hearst Foundation, the Shotmeyer Foundation, and the New Jersey Health Foundation.

